# Alignment-aware spatial inference of differential expression across tissue sections with MAISE

**DOI:** 10.64898/2026.12.09.772618

**Authors:** Qicheng Zhao, Celia M.T. Greenwood, Qihuang Zhang

## Abstract

Spatial transcriptomics can localize where gene expression differs between biological conditions, but such comparisons require registering tissue sections to a common frame. Since alignment error arises from an estimated spatial transformation, it is correlated across neighboring locations and is not attenuated by local smoothing. Therefore, inference conditional on the aligned coordinates understates the standard error of a local condition effect, and the shortfall grows where that effect varies more rapidly across space. Here we present MAISE (Multi-section Alignment-aware Inference of Spatial Effects), a two-stage method that treats alignment error as Berkson measurement error and carries it into spatially resolved differential expression analysis. MAISE registers sections with a conditional variational autoencoder, returns a covariance for each aligned coordinate, and flags locations it cannot match in the other section. MAISE then fits a spatially varying coefficient model with covariates for condition, library size, cell-type composition and segmented cell volume, and reports a standard error that adds the alignment contribution to the sampling contribution. In simulations, the gene-level false discovery proportion is 0.601 when alignment error is ignored and close to the nominal 0.05 when it is propagated. We apply MAISE to MERFISH sections from a Ts65Dn model of Down syndrome and to Visium sections from a 5xFAD model of Alzheimer’s disease. In the Ts65Dn comparison, all nine triplicated positive-control genes show positive disease-associated effects after covariate adjustment but not before, and interferon receptor and interferon-stimulated genes show their strongest increases near the subventricular zone.

## Introduction

Spatial transcriptomics encompasses a rapidly expanding set of technologies that profile gene expression while preserving the spatial context of cells and tissue architecture [1, 2]. Early applications emphasized the construction of molecular atlases to characterize cell types, tissue organization, and spatially structured transcriptional programs [3]. As these technologies mature, spatial transcriptomic studies increasingly compare tissues across biological or experimental conditions, including disease states, developmental stages, treatment, and genetic perturbations, to characterize how transcriptional programs change in space [4]. Consequently, a central question is no longer simply which genes differ between conditions, but where within the tissue these differences arise and how their magnitude varies across space. We refer to this problem as multi-section spatially resolved differential expression (SRDE) analysis. However, an observed difference between tissue sections at a given spatial location may arise from three conceptually distinct sources: imperfect spatial correspondence due to alignment error; differences in cellular composition or measurement processes, such as cell-type composition, cell segmentation and batch effects; or genuine condition-associated differences in gene expression. Only the third source is the object of inference, so a cross-section comparison has to separate it from the first two. Doing so requires methods that support spatially resolved comparisons across tissue sections while providing reliable estimation and inference for identifying truly condition-associated effects.

Answering where a condition effect arises requires an often implicit but unavoidable first step, namely establishing some form of correspondence across tissue sections. For example, VIMA uses learned representations of tissue patches across samples to define overlapping microniches and tests whether their abundance differs between cases and controls without explicit spatial registration [5]. Another approach to cross-sectional comparison is based on the original spatial coordinate system, which relies on a predefined rule to map locations in one tissue to their counterparts in another. This correspondence can be defined at different spatial resolutions, ranging from a single global comparison of whole sections, to discrete matching of anatomical domains, to continuous registration into a shared spatial coordinate system or representation [6]. Gaussian Process Spatial Alignment (GPSA) uses a probabilistic model based on deep Gaussian processes to register samples to a common coordinate system [7]. PASTE2 uses partial optimal transport to align tissue sections with incomplete spatial overlap [8]. Regardless of how it is constructed, however, the correspondence is unobserved and often estimated from the data. Existing workflows typically treat this estimated correspondence as fixed in subsequent analyses, without propagating uncertainty in the alignment or mapping into downstream statistical inference [9]. Treating an estimated quantity as fixed leaves its contribution out of the standard error, so the reported precision of a local effect is too high. This limitation is particularly important for spatially resolved differential expression analyses, in which fine-grained local effect estimates depend directly on the composition of spatial neighborhoods. Uncertainty in the estimated transformation moves the aligned coordinates and therefore changes which observations fall within a given neighborhood. Both the local condition effect and its standard error depend on which observations those are. Accounting for uncertainty in cross-section correspondence is therefore essential for reliable local estimation and inference in multi-section SRDE analysis.

Several classes of methods have been developed for cross-section gene pattern analysis, which can be broadly grouped into cross-section spatially variable gene (SVG) detection [10], pseudobulk differential expression analysis [11], differential spatial pattern (DSP) analysis [12–14], and SRDE analysis [15]. These approaches target distinct inferential questions. Cross-section SVG methods assess whether genes exhibit spatially structured expression and, in some settings, whether spatial expression patterns differ across tissue sections, without necessarily attributing such differences to a prespecified biological condition. In contrast, differential expression analysis targets expression changes associated with predefined groups or conditions. Pseudobulk approaches estimate these effects after aggregating expression across an entire tissue section or within predefined regions, thereby providing global or region-level comparisons. DSP methods address whether a gene’s spatial expression pattern differs across conditions. River prioritizes genes exhibiting such differences, whereas DESpace2 and SPADE formally test for them. SRDE methods instead seek to characterize where condition-associated expression differences occur within the tissue and how their magnitude varies across space.

For SRDE analysis, the primary focus of this study, existing methods address complementary parts of this problem. Approaches such as C-SIDE [16] model cellular composition when estimating differential expression in spatial transcriptomic data, whereas methods including River [12] and SpatialSPM [15] enable cross-section comparisons after spatial alignment. In concurrent work, spAlignDE [17] combines registration with local differential expression analysis and increases local uncertainty according to the risk of residual spatial mismatch and inflates the variance where compositions differ rather than adjusting the mean. What remains missing is a framework that carries uncertainty from the estimated alignment model itself into downstream spatial inference, including uncertainty shared across locations through a common spatial transformation, while allowing condition effects to be estimated after adjustment for measured differences in cellular composition, batch and other covariates.

These limitations become increasingly consequential as spatial transcriptomic technologies achieve finer spatial resolution [18]. Because alignment errors arise from an estimated spatial transformation, they are spatially correlated across nearby locations and therefore need not be attenuated by local smoothing. Their impact is also inherently scale dependent. Finer-resolution measurements resolve sharper spatial gradients that may be obscured at coarser resolution [19], but these same gradients increase sensitivity to positional error. For a given spatial displacement, the resulting error in an estimated condition effect is larger where that effect varies more rapidly across space. Thus, increasing measurement resolution alone does not eliminate alignment-induced uncertainty, as uncertainty in cross-section correspondence may persist even as spatial resolution improves. Explicitly quantifying and propagating this uncertainty is therefore increasingly important for reliable cross-condition inference at cellular and subcellular resolution.

Therefore, we introduce MAISE (**M**ulti-section **A**lignment-aware **I**nference of **S**patial **E**ffects), a unified framework that propagates uncertainty in cross-section alignment into downstream spatial inference. MAISE comprises two components: MAISE-map, a probabilistic alignment model that registers tissue sections and quantifies uncertainty in the aligned coordinates, and MAISE-infer, a spatially varying coefficient model that propagates this uncertainty into local effect estimates and their standard errors. We formulate alignment uncertainty as Berkson-type measurement error and extend two-stage uncertainty-propagation ideas [20, 21] to the setting in which alignment errors arise from a shared spatial transformation and are therefore correlated across neighboring locations.

## Results

### Overview of the framework

MAISE comprises two components, MAISE-map and MAISE-infer, which together provide a statistically principled framework for multi-section spatially resolved differential expression analysis while adjusting for covariates (Fig. 1).

**Fig. 1:**
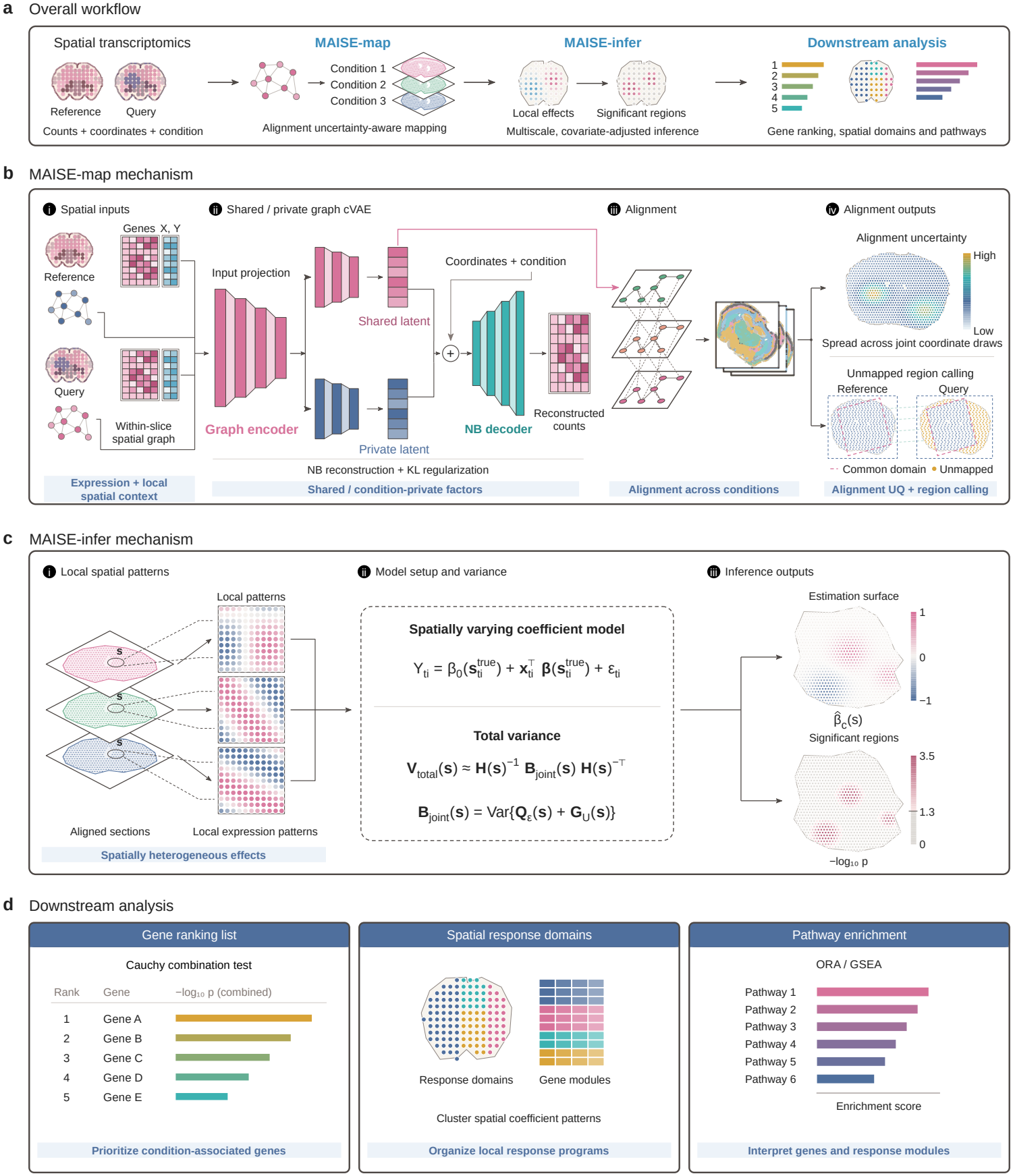
Overview of the MAISE framework. **a**, Overall workflow. MAISE-map aligns tissue sections using gene counts, spatial coordinates and condition labels. MAISE-infer estimates spatially varying condition effects while adjusting for covariates and accounting for alignment uncertainty. **b**, MAISE-map architecture. A graph-based conditional variational autoencoder integrates expression and local spatial context to learn shared and condition-specific latent representations. A negative binomial decoder reconstructs gene counts, while shared representations guide alignment to a common reference frame. Joint coordinate draws quantify alignment uncertainty, and regions with insufficient correspondence are identified as unmapped (yellow). **c**, MAISE-infer model and outputs. A spatially varying coefficient model relates gene expression *Y*_*ti*_ to covariates ***x***_*ti*_ at latent spatial coordinates 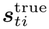. Covariate effects are estimated at coefficient-specific spatial scales. Response-sampling and alignment perturbations, ***Q***_*ε*_ and ***G***_*U*_, contribute to the joint score covariance ***B***_joint_. The sensitivity matrix ***H*** propagates this covariance into the total coefficient covariance **V**_total_ (Methods). Outputs include the estimated condition-effect surface 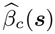 and local significance maps, where *β*_*c*_ = *β*_*jc*_ and *j*_*c*_ indexes the condition covariate in ***x***_*ti*_. **d**, Downstream analyses. The Cauchy combination test aggregates local *p*-values to rank genes by gene-level evidence. Clustering spatial coefficient patterns identifies response domains and gene modules. Over-representation analysis (ORA) and gene set enrichment analysis (GSEA) characterize associated pathways.

MAISE-map is a conditional variational autoencoder (cVAE) that learns both a shared latent representation across conditions and condition-specific latent representations. Reciprocal matches identified in the shared latent space are used as correspondence anchors for rigid registration, followed by a conformally gated thin-plate-spline (TPS) warp to a reference section. To quantify alignment uncertainty, we repeatedly resample the correspondence pairs according to their matching weights, and refit both the rigid transformation and TPS warp, yielding a distribution of aligned coordinates for each query spot. The empirical variation of these coordinates across bootstrap draws defines the spot-specific alignment covariance, which is subsequently propagated into MAISE-infer.

We next introduce MAISE-infer, which estimates spatially varying condition-associated effects while accounting for uncertainty in tissue alignment. Consider *T* tissue sections, with *N*_*t*_ spatial observations in section *t*. For observation *i* in section *t*, let *Y*_*ti*_ denote the preprocessed expression of a given gene, ***x***_*ti*_ ∈ℝ^*J*^ the vector of regression covariates, including condition status and other covariates, and 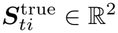 its latent true location in a common reference frame. We write 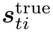 for its unobserved realized value. We consider the spatially varying-coefficient model

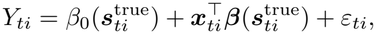

where *β*_0_(·) is a spatially varying intercept and ***β***(·) = (*β*_1_(·), …, *β*_*J*_ (·))^⊤^ represents the spatially varying covariate effects.

Because the true spatial locations are unobserved, uncertainty in tissue alignment can affect both local effect estimation and statistical inference. To account for this uncertainty, MAISE-infer adopts a Berkson-type measurement-error model,

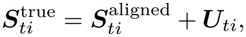

where 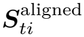 denotes the estimated aligned coordinate and ***U***_*ti*_ ∈ ℝ^2^ represents alignment error, with its distribution informed by the uncertainty quantified by MAISE-map. Rather than treating aligned coordinates as error-free, MAISE-infer propagates spatially correlated alignment uncertainty into the estimation and inference of local coefficient surfaces.

Together, MAISE-map and MAISE-infer provide a unified framework for multi-section spatially resolved differential expression analysis across spatial transcriptomic platforms and resolutions. By integrating alignment uncertainty propagation with flexible adjustment for biological and technical covariates, MAISE enables the localization of condition-associated transcriptional changes in both high- and low-resolution datasets. Further methodological details are provided in Methods.

### Benchmarking MAISE-map against existing methods using semi-synthetic data

We first consider four simulation scenarios representing increasing levels of alignment difficulty and use them to evaluate both the alignment accuracy and uncertainty quantification performance of MAISE-map (Fig. 2a). The simulations are constructed from a real Visium HD dataset to preserve realistic spatial organization and gene-expression patterns. These four scenarios represent increasing levels of alignment complexity: Scenario 1 serves as an undeformed control–control baseline with complete spatial overlap; Scenario 2 introduces spatially varying up- and downregulation of selected genes across four query clusters; Scenario 3 adds spatial deformation to the query section; and Scenario 4 further removes a contiguous reference region, leaving the corresponding query spots unmapped.

**Fig. 2:**
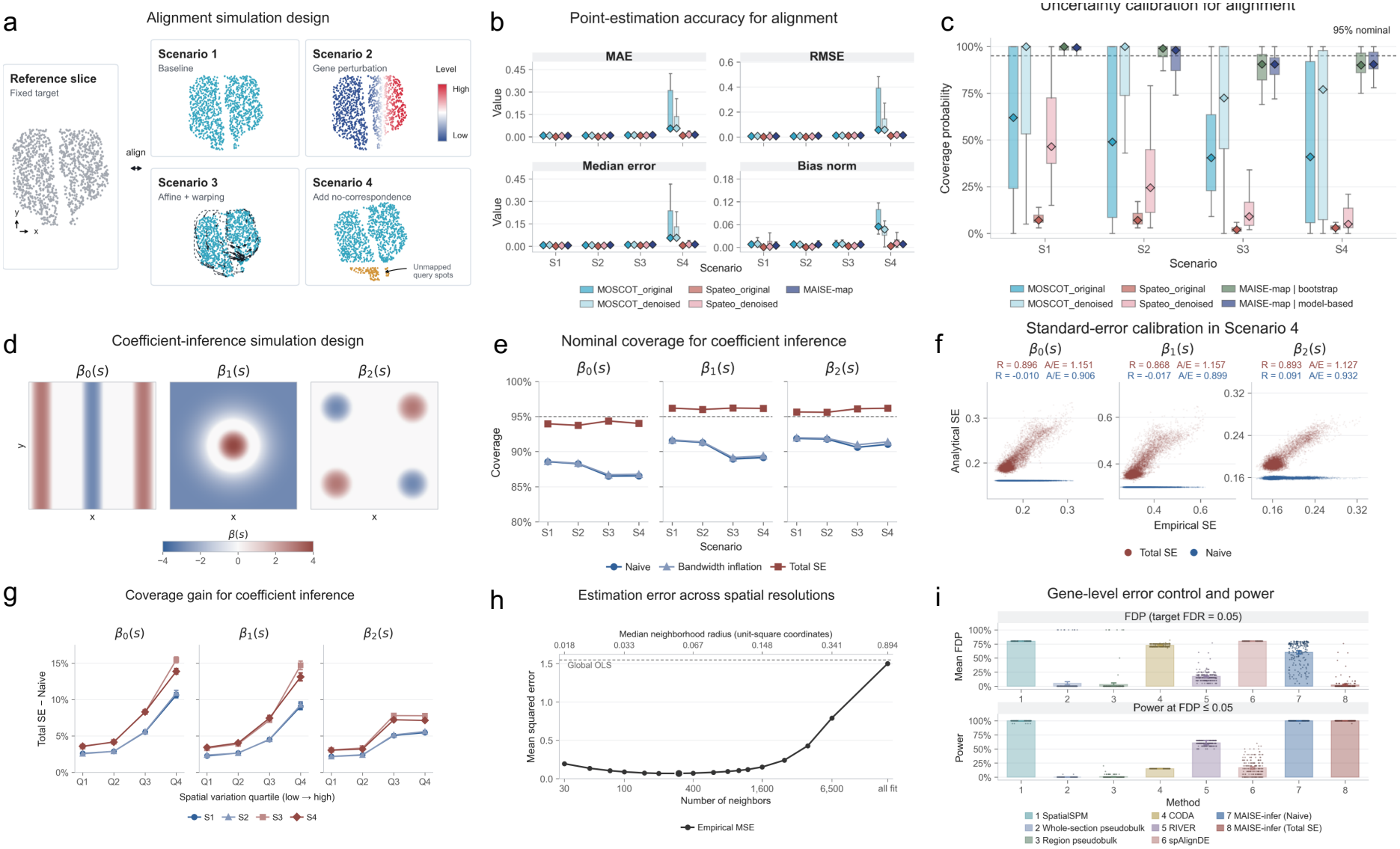
Simulation benchmarks for spatial alignment and downstream inference. **a**, Four alignment scenarios with a shared reference slice and progressively introduced expression perturbation, spatial deformation and unmatched query spots. **b**, Alignment accuracy measured by mean Euclidean alignment error (MAE), root mean squared error (RMSE), median alignment error and bias norm. **c**, Coverage of nominal 95% alignment uncertainty ellipses for MOSCOT, Spateo and MAISE-map, including bootstrap and model-based MAISE-map estimates. In **b**,**c**, each box spans the 25th to 75th percentiles across 30 simulation seeds. The horizontal line and filled diamond both mark the median. Whiskers extend to the most extreme observations within 1.5 interquartile ranges of the box. Results in **e–i** are based on 200 simulation trials per setting. **d**, True spatial coefficient surfaces for *β*_0_(*s*), *β*_1_(*s*) and *β*_2_(*s*), respectively. **e**, Nominal 95% pointwise coverage for Naive, Bandwidth inflation and Total SE intervals using aligned coordinates in S1–S4. **f**, Empirical versus analytical standard errors in S4, with Pearson correlations (*R*) reported for Total SE and Naive. A/E denotes the mean across fitted locations of the pointwise analytical-to-empirical standard error ratios. **g**, Nominal coverage gain (Total SE minus Naive) across quartiles of mean-surface spatial variation, quantified by *D*_∇_(***s***). **h**, Empirical mean squared error across adaptive neighborhood sizes for *β*_1_(*s*); the dashed line denotes global ordinary least squares. **i**, Mean false discovery proportion (FDP) in gene-level inference benchmarks (top) and statistical power at a target mean FDP of *≤* 0.05 (bottom).

We compare MAISE-map with two existing spatial alignment methods, MOSCOT [22] and Spateo [23]. For all scenarios, MOSCOT and Spateo are evaluated under two input settings. Specifically, each method is applied either directly to the original simulated expression data (`MOSCOT_original` and `Spateo_original`) or to the denoised expression profiles generated by MAISE-map (`MOSCOT_denoised` and `Spateo_denoised`). The latter setting provides a more comparable basis for evaluating the alignment procedures by reducing differences attributable solely to the input representation. It also allows us to assess whether the denoised shared representation learned by MAISE-map improves downstream alignment independently of the alignment model itself.

We evaluate performance from four complementary perspectives. First, point-estimation accuracy is assessed using the mean Euclidean alignment error (MAE), root mean squared error (RMSE), median alignment error, and bias norm. Here, bias norm is the Euclidean norm of the mean alignment-error vector across evaluated spots within each simulation replicate. Second, uncertainty quantification is evaluated using the coverage probability. Because neither MOSCOT nor Spateo provides a built-in procedure for quantifying alignment uncertainty for the aligned coordinates, we use a bootstrap empirical refitting procedure to obtain conditional uncertainty estimates for both methods. Although MAISE-map provides model-based uncertainty estimates directly, we also report empirical refitting estimates for MAISE-map to enable a direct and fair comparison. Third, we evaluate the ability of MAISE-map to identify unmapped regions. Because MAISE-map is the only method considered that explicitly detects unmapped spots, this evaluation is restricted to our approach. Performance is assessed by comparing the estimated and true proportions of unmapped spots, evaluating the false discovery proportion among spots classified as unmapped, and reporting the area under the precision–recall curve (AUPRC) and the area under the receiver operating characteristic curve (AUROC). Finally, we compare computational efficiency using runtime.

As shown in Figure 2b, under Scenario 1, which contains no condition-associated effects, spatial deformation, or unmapped regions, all methods achieve comparable point-estimation accuracy across the reported metrics. Similar performance is observed under Scenarios 2 and 3, which introduce simulated condition-associated effects and spatial deformation in the query tissue section, respectively. More pronounced differences emerge under Scenario 4, which additionally includes a contiguous unmapped region. MAISE-map, `Spateo_original`, and `Spateo_denoised` continue to exhibit low alignment errors across the reported metrics. In contrast, `MOSCOT_original` shows a substantial deterioration in point-estimation accuracy, with a median MAE of 0.056, compared with 0.014 for MAISE-map, together with consistently larger errors across the other evaluation metrics. Denoising improves the stability of MOSCOT under this more challenging setting. In particular, the interquartile range (IQR) of the MAE decreases from 0.050–0.310 for `MOSCOT_original` to 0.049–0.136 for `MOSCOT_denoised`, indicating substantially reduced variability in alignment accuracy across simulation replicates.

We next examine uncertainty quantification. Across all simulation scenarios, neither MOSCOT nor Spateo achieves satisfactory coverage (Fig. 2c). Although denoising with MAISE-map improves the coverage of MOSCOT, as observed for `MOSCOT_denoised`, coverage remains well below the nominal level in Scenarios 3 and 4, which introduce spatial deformation and an unmapped region. Spateo also exhibits substantial undercoverage under both input settings, although `Spateo_denoised` achieves much higher coverage in Scenario 1 than `Spateo_original`. This behavior may arise from the use of variational approximations and plug-in estimation of selected model parameters, both of which can lead to underestimated uncertainty. Bootstrap-based uncertainty estimates for MAISE-map are less stable than its model-based uncertainty estimates, reflecting the limited number of bootstrap refits used because repeated empirical refitting is computationally intensive. With a finite number of refits, the bootstrap covariance itself is estimated with Monte Carlo error, and can contribute to undercoverage when constructing Gaussian confidence regions [24]. Overall, these results demonstrate that the uncertainty quantification provided directly by MAISE-map is substantially more reliable than that obtained for the competing methods.

We additionally evaluate the ability of MAISE-map to identify regions that should remain unaligned. In Scenarios 1–3, which contain no truly unmapped spots, the median proportion classified as unmapped is 0%, indicating negligible false-positive detection. In Scenario 4, where 10.7% of spots are truly unmapped, MAISE-map identifies a median of 7.6% as unmapped. At a *q*-value threshold of 0.10, the median false discovery proportion is 0.112, close to the nominal level. Discrimination between mapped and unmapped spots is also strong, with median AUPRC and AUROC values of 0.752 and 0.873, respectively.

Beyond alignment accuracy and uncertainty quantification, we compare computational efficiency across methods using median runtime over replicate fits. With GPU acceleration enabled for all methods, both MAISE-map and Spateo align two sections containing 10,000 spots each in under 20 seconds, whereas MOSCOT requires approximately two to three times as long.

### Simulation evaluation of MAISE-infer under alignment uncertainty

We next evaluate how propagating alignment uncertainty from MAISE-map affects downstream statistical inference in MAISE-infer. We first assess the consequences of treating the estimated aligned coordinates as fixed, thereby demonstrating the importance of properly propagating alignment uncertainty into downstream inference. We further examine how the inferential impact of alignment uncertainty depends on the local gradient of the spatially varying coefficient surfaces. We then vary the bandwidth of the local model to evaluate the benefit of localized spatial inference over whole-section analysis. Finally, we assess spot-level calibration and aggregate spot-level inference using the Cauchy combination test [25] to obtain gene-level inference for spatially varying condition effects.

To evaluate downstream inference systematically, we conducted simulation studies across the four alignment scenarios described above. In each scenario, MAISE-infer is applied to the aligned coordinates obtained from MAISE-map, and performance is evaluated across three underlying coefficient surfaces with distinct spatial patterns (Fig. 2d). These settings allow us to assess both the calibration of spatially varying effect estimates and the extent to which alignment uncertainty propagates into downstream statistical inference.

We evaluate MAISE-infer under three fitting configurations that progressively account for alignment uncertainty: `Naive, Bandwidth inflation`, and Total `SE. Naive treats` the estimated aligned coordinates as fixed and error-free. `Bandwidth inflation` incorporates alignment uncertainty into point estimation by enlarging the local neighborhood, whereas `Total SE` further propagates this uncertainty into variance estimation and statistical inference. This stepwise comparison allows us to quantify the consequences of ignoring alignment uncertainty and the inferential gains achieved by progressively accounting for it. Details of the simulation design and implementation are provided in the Methods.

We first assess the pointwise coverage of confidence intervals obtained under the three configurations. Across all coefficient surfaces and alignment scenarios, both `Naive` and `Bandwidth inflation` show substantial undercoverage, indicating that adjustment of point estimation alone is insufficient to achieve valid inference. By contrast, `Total SE` markedly improves pointwise coverage (Fig. 2e). To examine the source of this improvement, we compare the analytical standard errors from each configuration with empirical standard errors calculated across simulation replicates, which provide a direct benchmark for the sampling variability of the coefficient estimates. Standard errors from `Total SE` closely track their empirical counterparts, showing strong agreement across coefficient surfaces and alignment scenarios (shown for S4 in Fig. 2f). In contrast, standard errors from `Naive` show little correspondence with the empirical variability, with Pearson correlation coefficients close to zero in most settings. As a baseline, we also fit MAISE-infer using the true coordinates to remove alignment error and isolate the intrinsic calibration of the inferential model. Across the four scenarios, pointwise coverage using the true coordinates ranges from 90.8% to 91.2% for *β*_0_ and from 93.3% to 93.5% for *β*_2_, compared with 86.5–88.6% and 90.6–91.9%, respectively, for `Naive` using aligned coordinates. Furthermore, we evaluate pointwise Type I error and power at matched realized false-positive rates. `Total SE` maintains Type I error control within exact-null regions across the different coefficient surfaces, while incurring negligible loss of power relative to `Naive` when comparisons are made at matched false-positive rates.

We next examine how the inferential impact of alignment uncertainty depends on the sharpness of the underlying spatial effect surface. We quantify local surface sharpness using a gradient-based measure, *D*_∇_(***s***), as defined in the Methods. Across all three coefficient surfaces and alignment scenarios, the gain in pointwise coverage achieved by `Total SE` generally increases across higher quantiles of *D*_∇_(***s***) (Fig. 2g). This pattern indicates that propagating alignment uncertainty is most consequential in regions where the underlying spatial effect varies rapidly. We additionally benchmark MAISE-infer against spAlignDE under Scenario 3. spAlignDE applies uncertainty adjustment to spots with estimated alignment uncertainty above the median. Although coverage among adjusted spots shows a similar dependence on local spatial gradients, unadjusted spots exhibit substantial undercoverage, with coverage rates of 77.30% and 72.86% in the Q3 and Q4 gradient strata, respectively. Overall, spAlignDE reduces the empirical false-positive rate (FPR) from 17.8% to 12.3% after uncertainty adjustment, whereas MAISE-infer with Total SE achieves an FPR of 3.3%, near the nominal 5% level. At a matched empirical FPR of 5%, MAISE-infer maintains high power (95.56% with Total SE and 95.72% with Naive), compared with 68.45% for uncertainty-adjusted spAlignDE and 83.09% without adjustment.

We next use simulations to examine the need for local spatial modeling by systematically varying the neighborhood size used to estimate each spatially varying coefficient. As the neighborhood expands, the model becomes progressively less local and approaches a whole-section analysis; at the limiting case, we fit a global ordinary least-squares model using all spots in the section. For the condition-effect surface *β*_1_(***s***) in Scenario 3, the empirical mean squared error (MSE) is minimized at an intermediate neighborhood size, whereas the global model yields the largest MSE, indicating that the optimal spatial resolution depends on the structure of the underlying effect surface (Fig. 2h).

We further evaluate whether spot-level inference from MAISE-infer can be aggregated using the Cauchy combination test to identify multi-section spatially resolved differentially expressed genes. We compare MAISE with four classes of existing approaches, including multi-section SRDE analysis using SpatialSPM [15] and spAlignDE [17], DSP gene prioritization using River [12], cross-section SVG detection using CODA [10], and conventional whole-section and region-level pseudobulk analyses. Each simulation comprises 100 genes, including 80 genes with no condition effect and 20 genes with spatially varying condition effects, while incorporating potential confounders such as batch effects and cell-type composition. The simulation design is described in Methods.

As shown in Fig. 2i, we evaluate the false discovery proportion (FDP) and compare power among procedures that maintain FDP at or below 0.05. Power in the lower panel is evaluated on held-out trials using five-fold cross-fitting, with thresholds selected on training trials to maximize power subject to mean FDP ≤ 0.05. MAISE-infer using `Total SE` achieves the desired error-control level, with mean FDP close to 5%. By contrast, the naive analysis, which ignores alignment uncertainty, shows substantial inflation in false discoveries, with a mean FDP of 0.601. SpatialSPM and spAlignDE are even more severely miscalibrated in this setting, identifying all 100 simulated genes as significant. Whole-section and region-level pseudobulk analyses maintain low FDPs of approximately 5%, but at a substantial cost in sensitivity, with little to no power to detect truly condition-associated genes. Under this separate calibration, Total SE, Naive and SpatialSPM all achieve nearly 100% power in this four-section benchmark.

### MAISE accounts for spatially varying technical confounding in high-resolution spatial transcriptomics

We next apply MAISE to a MERFISH dataset comprising one wild-type (WT) and one Ts65Dn Down syndrome (DS) mouse brain section at 6 months of age [26], to investigate spatially resolved disease-associated transcriptional changes. The WT and DS sections contain 96,805 and 66,928 segmented cells, respectively, with expression measured for a panel of 495 genes. We first align the two sections using MAISE-map (Fig. 3a) and then estimate spatially varying disease-associated effects using MAISE-infer. MAISE-map classifies 6,857 of the 66,928 DS query cells (10.25%) as unmapped. These cells are excluded from downstream fitting with MAISE-infer, leaving 60,071 query cells.

**Fig. 3:**
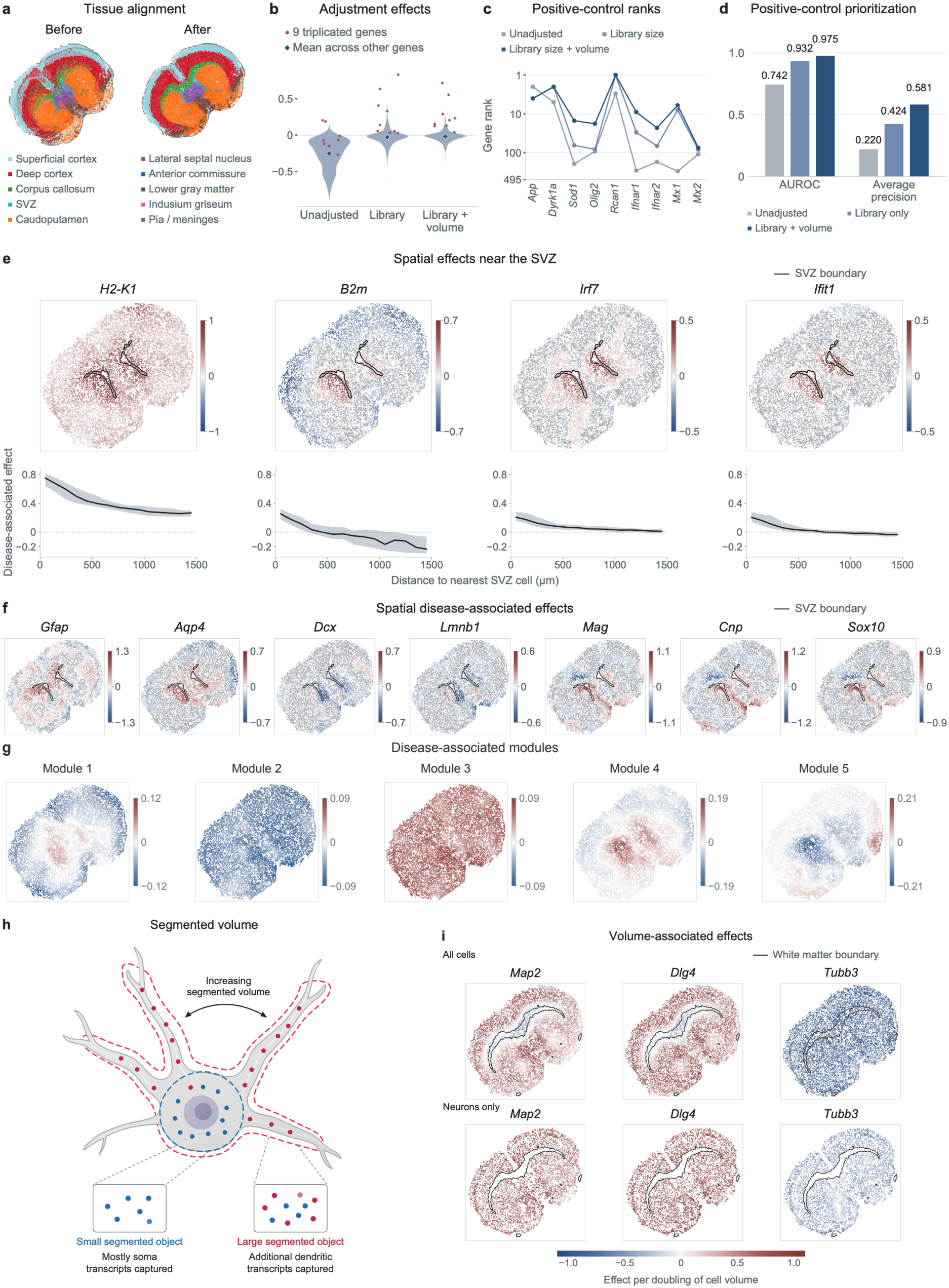
Alignment, covariate adjustment and spatially varying effects in MERFISH. **a**, Reference–query overlays before and after MAISE-map alignment. **b**, Disease effects on log-normalized gene expression, averaged across fitted locations for each gene. Models are unadjusted, adjusted for library size, or adjusted for both library size and cell volume. Rust-colored points mark the nine triplicated positive-control genes. Violins show the distribution of effects across the other 486 genes, and blue diamonds mark their mean in each model. **c**, Descending effect-based ranks of the nine controls among 495 genes, with a logarithmic, inverted rank axis. **d**, AUROC and average precision for positive-control recovery using the same ranking scores. **e**, Fully adjusted disease-associated effects for *H2-K1, B2m, Irf7* and *Ifit1* (top), and their profiles with distance to the nearest SVZ cell (bottom). Black contours denote inferred SVZ boundaries. Lines and shading show medians and interquartile ranges across fitted locations in consecutive 100-*µ*m distance bins, using all 6,432 locations within 1,500 *µ*m. **f**, Corresponding spatial effect maps for *Gfap, Aqp4, Dcx, Lmnb1, Mag, Cnp* and *Sox10*. In **e**,**f**, effects are on the log-normalized expression scale, and local *P* values are adjusted using the Benjamini–Hochberg procedure across all fitted locations separately for each gene. Locations with *q ≥* 0.05 are shown in gray. **g**, Mean disease-status coefficients on the standardized-response scale for five gene modules, containing 136, 127, 93, 81 and 58 genes, respectively. **h**, Conceptual illustration of compartment sampling under different segmentation extents; the dots are illustrative. **i**, Volume-associated coefficients for *Map2, Dlg4* and *Tubb3*, using all cells (top) or neuron-restricted fits (bottom). Colors show the estimated change in log-normalized gene expression per doubling of segmented volume, holding library size fixed and adjusting for disease status. Black contours denote inferred white-matter boundaries.

Before estimating disease-associated effects, we examine potential sources of technical variation between sections. We observe a substantial imbalance in library size, with a median of 466 transcripts per cell in the WT section compared with 194 in the DS section. Further examination of all six sections in Feng et al. [26] shows that median library size varies widely within each genotype (191–466 transcripts per cell in WT and 194–549 in DS), suggesting that this difference reflects technical variation rather than a disease effect.

Although size-factor normalization accounts for differences in total transcript counts, subsequent log(1 + *x*) transformation can introduce residual depth-dependent bias in mean expression [27]. We therefore include log library size as an additional covariate to account for residual sequencing-depth effects [28–30].

We also observe substantial differences in segmented cell volume, with a median of 1,147.8 *µ*m^3^ in the WT section compared with 371.0 *µ*m^3^ in the DS section. In MERFISH, cell-level expression is obtained by assigning spatially resolved transcripts to segmented cells. Because the tissue sections are only 10 *µ*m thick, individual cells may be partially captured [26]. Conventional volume normalization applies a common scaling factor across genes [26], implicitly assuming uniform subcellular transcript distributions. However, transcripts exhibit distinct subcellular localization patterns [31], potentially introducing gene-specific biases under uniform volume normalization. We therefore include segmented cell volume as a covariate with gene-specific coefficients in MAISE-infer, allowing its association with measured expression to differ across genes.

We therefore compare three model specifications: an unadjusted model, a model adjusting for library size alone, and a model adjusting for both library size and segmented cell volume. In the unadjusted analysis, the distribution of disease-associated effects is systematically shifted toward negative values (Fig. 3b). This bias is also apparent for the nine triplicated genes in the MERFISH panel, which serve as positive controls because increased gene dosage in Ts65Dn is expected to produce higher expression relative to WT. The negative shift is consistent with our quality-control analysis showing substantially greater library size in the WT section than in the DS section. In contrast, both adjusted models largely eliminate the negative shift, with the overall distribution of estimated effects centered near zero. Notably, all nine triplicated genes exhibit positive mean disease-associated effects under both adjusted models.

We next assess the impact of covariate adjustment on gene prioritization by comparing the rankings of the nine triplicated positive-control genes across the three model specifications (Fig. 3c). In the unadjusted model, several triplicated genes, including *Sod1, Olig2* and *Ifnar1*, rank unexpectedly low based on their estimated disease-associated effects. Their rankings improve substantially after library-size adjustment and further improve with the inclusion of segmented cell volume, suggesting complementary contributions of the two covariates. Consistently, both the area under the receiver operating characteristic curve (AUROC) and average precision (AP; Methods) show progressive improvements across the three models (Fig. 3d), indicating more effective prioritization of known triplicated genes. To further assess biological concordance, we compare gene rankings with an independent reference set of Down syndrome-associated genes [32]. Of these, 32 are represented in the MERFISH panel, including six of the nine triplicated positive-control genes. Among the 50 genes with the smallest gene-level disease-association *p*-values in each model, the number overlapping this reference set increases from 4 in the unadjusted model to 7 after library-size adjustment and 9 with additional volume adjustment. Together, these findings support the importance of adjusting for both library size and segmented cell volume when estimating disease-associated effects in this dataset.

We next examine the spatially varying disease-associated effects of selected triplicated genes under the fully adjusted model to assess whether they exhibit pronounced spatial heterogeneity. *Rcan1, Dyrk1a* and *App* show broadly positive Down syndrome-associated effects across the section, whereas *Mx1* and *Olig2* exhibit marked spatial heterogeneity. Stronger cortical effects for *Mx1* are consistent with its reported induction across cortical cell types in Ts65Dn mice, potentially reflecting neuroinflammatory activity [26]. By contrast, *Olig2* shows stronger positive effects and a concentration of significant locations in the subventricular zone (SVZ), consistent with its elevated expression in trisomic neural progenitors and increased numbers of OLIG2-positive cells in embryonic Ts65Dn germinal zones [26, 33]. SVZ-associated changes also involve interferon signaling. *Ifnar1* and *Ifnar2*, triplicated genes encoding the two type I interferon receptor subunits, show broadly positive effects, with larger estimates and stronger statistical support near the SVZ. Increased interferon receptor dosage can enhance interferon responsiveness and downstream interferon-stimulated gene (ISG) expression in Down syndrome [34, 35]. Notably, the ISGs *Irf7* and *Ifit1*, together with the major histocompatibility complex class I (MHC-I)-associated genes *H2-K1* and *B2m*, show stronger positive effects near the SVZ, with estimated effect sizes varying markedly with distance from this region (Methods; Fig. 3e). The exposure of the SVZ niche to cerebrospinal fluid and the involvement of the choroid plexus in type I interferon responses provide a plausible microenvironmental context for this localization [36].

Spatial heterogeneity extends beyond interferon-related changes. Near the SVZ, positive effects for the astrocyte-associated genes *Gfap* and *Aqp4* accompany negative effects for the neuroblast-associated gene *Dcx* and the nuclear lamina gene *Lmnb1*, suggesting altered glial and progenitor-associated transcription [26]. The oligodendrocyte-lineage and myelin-associated genes *Mag, Cnp* and *Sox10* also share similar spatial effect patterns, with positive effects near the SVZ and negative effects in the cortex (Fig. 3f). The cortical reductions align with reports of impaired oligodendrocyte differentiation and myelination in Down syndrome [37]. Together, these findings reveal region-dependent neuroimmune and glial transcriptional changes that cannot be adequately summarized by a uniform section-wide effect.

To identify coordinated spatial patterns of disease-associated expression changes, we cluster the estimated effect profiles across the measured gene panel into five modules (Methods; Fig. 3g). Over-representation analysis reveals distinct cellular and functional associations. Module 4 is enriched for OPC–Oligo and Astro–Epen marker genes (*q* = 2.08 × 10^−7^ and 0.0240, respectively; Methods), consistent with the glial-associated changes observed near the SVZ, including those involving *Gfap* and *Aqp4*. Module 2 is enriched for E2F targets and chromatin organization, highlighting proliferative and epigenetic processes implicated in neural progenitor dysfunction in DS models [38, 39]. Module 5 is enriched for synaptic processes, including positive regulation of excitatory postsynaptic potential and regulation of synaptic plasticity, and for cellular-component annotations including the dendritic tree, dendritic shaft and somatodendritic compartment. These enrichments are consistent with the abnormalities in synaptic plasticity and dendritic spine structure reported in Ts65Dn mice [40, 41].

The enrichment of synaptic and dendritic compartment-associated genes suggests that subcellular organization may contribute to the disease-associated transcriptional changes observed in DS. This finding motivates us to investigate whether the estimated volume-associated coefficients can provide indirect information about gene-specific subcellular transcript localization. At comparable library sizes, a positive volume-associated coefficient may reflect greater relative representation of transcripts localized to cellular compartments more extensively captured by larger segmentation masks, such as dendrites, whereas a negative coefficient may reflect preferential localization to the soma (Fig. 3h). Provided that differences in cell-type composition and other sources of technical variation are adequately accounted for, these coefficients may therefore serve as indirect proxies for subcellular transcript localization preferences. We therefore examine the spatially varying volume-associated coefficients estimated by MAISE-infer. For *Map2*, the estimated coefficient exhibits marked spatial heterogeneity, with negative associations in white matter and positive associations in surrounding gray matter (Fig. 3i). The negative associations may reflect differences in cellular composition, as white matter contains relatively few neuronal somata and is enriched in oligodendrocytes and other glial populations [42]. By contrast, positive associations in gray matter are consistent with greater recovery of dendritically localized *Map2* transcripts as larger segmentation masks capture more dendritic compartments [43]. Restricting the analysis to neuronal cells provides further support for a within-neuron contribution to these associations (Methods; Fig. 3i). Similarly, *Dlg4*, another dendritically localized transcript [44, 45], exhibits a comparable spatial pattern, whereas *Tubb3* shows a distinct volume-associated profile (Fig. 3i). Together, these findings suggest that spatially varying volume-associated coefficients may capture gene-specific differences in cellular compartment sampling, providing a potential indirect indicator of subcellular transcript localization preferences while highlighting the importance of gene-specific volume adjustment.

### MAISE accounts for cell-type composition in lower-resolution spatial transcriptomics

We apply MAISE to a Visium dataset from a mouse model of Alzheimer’s disease [46], in which the 55-*µ*m spot diameter results in substantial cell-type mixing. We analyze two brain sections collected at 12 months of age, one from a wild-type (WT) mouse and one from a 5xFAD mouse. We select these two sections because they are matched for age and sex and are profiled on the same Visium slide. We first register the two sections using MAISE-map (Fig. 4a) and subsequently apply MAISE-infer to all genes passing the prespecified filtering criteria (Methods). MAISE-map classifies 73 of the 2,636 5xFAD query spots (2.77%) as unmapped, and these spots are excluded from downstream fitting with MAISE-infer.

**Fig. 4:**
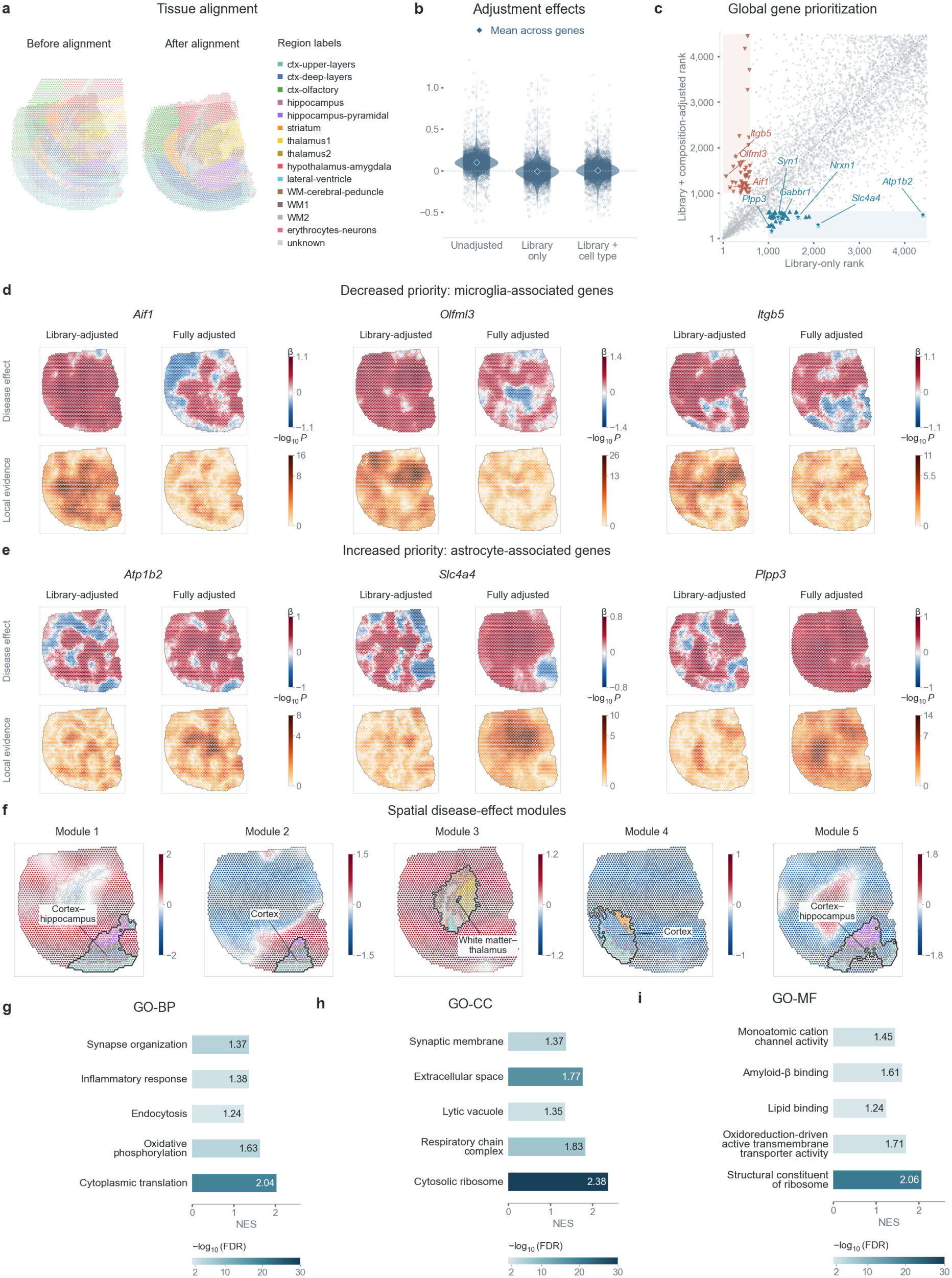
Spatial alignment, covariate adjustment and functional characterization in the Visium WT/5xFAD comparison. **a**, Tissue sections before and after MAISE-map alignment. Colors indicate anatomical region labels. **b**, Distributions of spatially averaged disease-associated coefficients across 4,487 genes under an unadjusted model, a model adjusting for log library size, and a fully adjusted model additionally including cell2location-derived microglial and astrocytic proportions. Points represent genes and diamonds indicate the mean across genes. **c**, Gene-level significance ranks under library-only and fully adjusted models. Teal and rust triangles indicate increased-priority genes (library-only rank *>* 1,000 and fully adjusted rank ≤600) and decreased-priority genes (library-only rank ≤600 and fully adjusted rank *>* 1,000), respectively. Stars identify selected examples; the dashed line denotes equal ranks. **d**,**e**, Spatial disease-associated coefficients (top) and local evidence (bottom) for *Aif1, Olfml3* and *Itgb5* (**d**), and *Atp1b2, Slc4a4* and *Plpp3* (**e**), comparing library-only and fully adjusted models. Local evidence is shown as −log_10_(*P*), where *P* is the pointwise *P* value for the disease effect at each fitted location before multiple-testing adjustment. **f**, Five modules obtained by clustering the gene-wise disease-associated coefficient surfaces of 1,939 genes with gene-level BH-adjusted *P <* 0.05 in the fully adjusted model. Modules 1–5 contain 495, 464, 456, 362 and 162 genes, respectively. Colors show the mean scaled coefficient within each module. Outlined relative hotspots reflect an increased fraction of module genes with nominal local *P* ≤ 0.05 compared with the corresponding fraction across all 1,939 genes; hotspot sites are colored by anatomical region. **g–i**, Representative significant Gene Ontology biological process (**g**), cellular component (**h**) and molecular function (**i**) terms from GSEA of all 4,487 genes in the fully adjusted model. Bars show normalized enrichment scores (NES), and colors show − log_10_(FDR).

To assess the impact of covariate adjustment on estimated spatial disease-associated effects, we fit MAISE-infer under three model specifications: disease status alone; disease status with additional adjustment for log library size; and disease status with adjustment for both log library size and cell-type composition. The latter estimates disease-associated expression differences at fixed microglial and astrocytic proportions, helping distinguish associations related to changes in cellular composition from those that persist at comparable glial proportions. We focus on these cell types because they are prominently involved in AD-associated neuroinflammation and gliosis [47]. Their proportions were estimated using cell2location [48] (Methods).

As shown in Fig. 4b, the disease-status-only model exhibits a systematic positive shift in estimated effects across genes, consistent with the higher median UMI count in the 5xFAD section (1.423 times that of WT). This shift is largely eliminated in both models that adjust for library size.

More importantly, adjustment for cellular composition substantially alters the prioritization of genes associated with AD. Comparing gene rankings obtained with MAISE-infer under the two adjusted models reveals two distinct patterns: attenuation of some disease-associated signals and increased prioritization of previously masked associations. These changes highlight the influence of cellular composition on the estimation and prioritization of AD-associated gene effects. For example, the microglia-associated genes *Aif1* [49], *Olfml3* [50] and *Itgb5* [51] fall from ranks 160, 70 and 286 to 1,119, 1,371 and 1,806, respectively, after additional adjustment for estimated microglial and astrocytic proportions (Fig. 4c,d). Their estimated effects also decrease, suggesting that differences in cellular composition contribute to the associations observed after library-size adjustment. Conversely, we identify 40 potentially masked genes, defined as those ranked *>* 1,000 before compositional adjustment but within the top 600 afterward. These include the astrocyte-associated genes *Atp1b2, Slc4a4* and *Plpp3*, which move from ranks 4,402, 2,097 and 1,076 to 521, 303 and 169, respectively (Fig. 4c,e). Similarly, the synaptic genes *Gabbr1, Nrxn1* and *Syn1* rise from ranks 1,265, 1,656 and 1,219 to 357, 472 and 475, respectively (Fig. 4c). Together, these findings demonstrate that accounting for cellular composition substantially alters the estimated disease-associated effects and gene prioritization beyond library-size adjustment.

Despite this reprioritization, genes in curated signatures of disease-associated microglia (DAM; 101 genes) [52] and disease-associated astrocytes (DAA; 147 genes) [53] retain broadly consistent rankings between the two models (Methods). Representative genes remain highly ranked: *Trem2, Tyrobp, Apoe* and *C4b* shift from ranks 6, 20, 48 and 11 under library-size adjustment alone to 39, 38, 36 and 7 after additional adjustment for cellular composition, respectively. Their spatial disease-effect patterns are also largely preserved, with high gene-wise Pearson correlations between the estimated coefficient surfaces across spots under the two models. Together, these findings suggest that adjustment for cellular composition retains prominent AD-associated transcriptional patterns while refining gene prioritization.

To characterize spatial patterns of disease-associated transcriptional changes, we cluster significant genes from the fully adjusted model into five modules with distinct functional enrichments and spatial distributions (Methods; Fig. 4f). Module 1 is enriched for synapse assembly (FDR = 4.57 × 10^−7^; *Lrrtm4, Cacna1a* and *Grin1*), with predominantly positive spatially averaged effects and a relative hotspot spanning the upper and deep cortical layers and parts of the hippocampus. Module 2 is enriched for the synaptic vesicle cycle (FDR = 3.57 × 10^−5^; *Snap25, Ppp3ca* and *Syt1*), with relative hotspots in the upper and deep cortical layers and the olfactory cortex but a median spatially averaged effect near zero, indicating regional heterogeneity with little overall directional shift. Module 3 shows predominantly positive effects and relative hotspots in white matter and the thalamus, with enrichment for ensheathment of neurons (FDR = 7.46 × 10^−7^) and glial cell differentiation (FDR = 1.94 × 10^−6^). Its members include *C4b, Serpina3n* and *Gfap*, consistent with glial responses reported in 5xFAD mice [53, 54]. By contrast, modules 4 and 5 exhibit predominantly negative effects. Module 4 is enriched for oxidative phosphorylation (FDR = 9.76 × 10^−9^; *mt-Co3, Ndufa6* and *Cox7a2*), with broadly negative effects across the tissue, whereas module 5 is enriched for cytoplasmic translation (FDR = 1.53 × 10^−41^; *Rps12, Rps8* and *Rpl26*), with relative hotspots in cortical and hippocampal regions. These latter modules highlight mitochondrial and translational processes implicated in AD-related neuronal dysfunction [55, 56].

Finally, we perform gene set enrichment analysis (GSEA) using gene-level disease-association evidence from the model adjusted for log library size and estimated microglial and astrocytic proportions (Methods; Fig. 4g–i). Significant Gene Ontology (GO) terms highlight three major functional themes. The first encompasses synapse organization (FDR = 7.1 × 10^−6^), synaptic membrane and monoatomic cation channel activity, with leading-edge genes including *Nrxn1, Syn1* and *Grin1*, alongside the complement-associated genes *C1qa, C1qb* and *C1qc*, consistent with synaptic and complement-mediated processes implicated in AD [57]. The second includes inflammatory response, endocytosis, amyloid-*β* binding, lipid binding and lytic vacuole, with leading-edge genes such as *Trem2, Apoe, Clu* and *Lpl*, together with the lysosomal genes *Ctsb, Ctsd* and *Npc2*, highlighting immune and endolysosomal pathways associated with AD [58, 59]. The third comprises oxidative phosphorylation (FDR = 1.1 × 10^−5^) and cytoplasmic translation (FDR = 3.0 × 10^−20^), with related enrichment for respiratory chain complex, cytosolic ribosome and structural constituent of ribosome. Leading-edge genes include *Cox, Nduf* and *Uqcr* family members and ribosomal *Rpl*/*Rps* genes, implicating mitochondrial and translational processes previously linked to AD [55, 56].

## Discussion

Here, we present MAISE, a framework for multi-section spatially resolved differential expression analysis that integrates probabilistic tissue alignment with covariate-adjusted spatial inference. By propagating alignment uncertainty into the estimation of spatially varying condition-associated effects, MAISE enables calibrated statistical inference and localization of transcriptional differences across tissue sections. This integrated approach facilitates the characterization of spatial and cellular heterogeneity in condition-associated transcriptional responses. Its flexible multivariable formulation further accommodates biological and technical covariates, allowing adjustment for measured sources of variation while quantifying their spatially varying associations with gene expression.

The framework requires spatial correspondence across sections that can be defined independently of the condition effect under investigation. The condition-effect coefficient *β*_*c*_(*s*), where *c* indexes the condition covariate, is interpretable only if *s* retains a common anatomical meaning across conditions. Where correspondence is absent, the condition contrast lacks a well-defined anatomical interpretation. The key criterion is therefore whether correspondence can be defined independently of the effect being tested. For example, tumors may contain well-defined but disease-specific structures without direct counterparts in normal tissue. Spatial analyses in such settings may instead focus on tumor-specific features, including invasive fronts, tumor–stroma boundaries and cellular neighborhoods [60, 61]. Intermediate settings arise in organs composed of repeated anatomical units, such as liver lobules, intestinal crypts, nephrons and follicles, where correspondence may be established within individual units but not across entire sections. When inference aggregates information across comparable units, approximately independent unit-level alignment errors may partly average out, whereas spatially correlated errors arising from a shared section-level transformation may persist. Condition-associated tissue deformation presents a further challenge, as correspondence may be preserved in some regions but lost in others, potentially as part of the biological response itself. Accordingly, the proportion of locations classified as unmapped by MAISE-map provides an indication of the spatial extent over which cross-section comparisons are supported, rather than merely reflecting alignment quality. Beyond tissue registration, the broader statistical contribution is the propagation of coordinate uncertainty into spatial effect estimation, whereby uncertainty in estimated coordinates affects spatial estimates through the gradients of the underlying mean surfaces and the covariance structure of coordinate errors. This principle also applies to analyses based on inferred anatomical coordinates, such as the portal-to-central axis of liver lobules, the intestinal crypt–villus axis and distance to a tumor invasive front, where coordinates derived from molecular or morphological features are often treated as known. The same uncertainty propagation approach could be extended to these settings, provided that the covariance of the estimated coordinates can be quantified. Whereas MAISE-map provides such estimates for tissue registration, developing corresponding uncertainty estimators for other anatomical coordinate systems remains beyond the scope of this study.

The interpretation of covariate-adjusted condition effects depends on the biological and technical roles of the included covariates. Adjustment for technical or sampling differences can reduce associated bias, as illustrated by the inclusion of library size and segmented cell volume in our MERFISH analysis. However, some covariates may themselves be affected by the condition under study. In our 5xFAD application, for example, changes in glial proportions may form part of the disease-associated response. Adjusting for cellular composition therefore targets condition-associated expression differences at fixed composition, rather than simply removing unwanted variation. Adjusted and unadjusted contrasts may both be biologically informative but address different questions, emphasizing the importance of selecting covariates according to the scientific estimand of interest. Nevertheless, covariate adjustment cannot eliminate unmeasured sources of variation. In particular, the use of one section per condition in our applications limits biological replication and precludes separating condition-associated effects from section-specific variation. Moreover, MAISE-infer currently treats estimated covariates, such as deconvolved cell-type proportions, as known, without propagating their estimation uncertainty into the reported standard errors. Extending the draw-based uncertainty propagation framework to incorporate uncertainty in estimated covariates represents an important direction for future work.

## Methods

### Details of MAISE-map

#### Data notation

Let *T* denote the number of tissue sections, with *t* ∈ {1, …, *T*} indexing sections and *N*_*t*_ denoting the number of spots in section *t*. For each alignment, *t*_ref_ and *t*_qry_ index the reference and query sections.

The two sections are jointly preprocessed before fitting MAISE-map. After restricting to the *N*_shared_ genes shared by the two sections, let

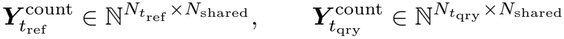

denote the corresponding raw count matrices, where 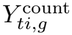 is the count for gene *g* at spot *i* in section *t*. Encoder features are constructed as described in “Implementation details for MAISE.” If *N*_enc_ genes are retained, the standardized encoder inputs are denoted by

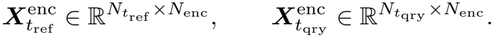

The decoder uses the corresponding raw counts for these genes and models them with a negative-binomial likelihood.

For *t* ∈ {*t*_ref_, *t*_qry_}, let

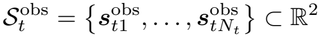

denote the observed spatial coordinates in section *t*. For spot *i*, 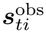 denotes its coordinate before registration, whereas 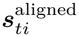 denotes its estimated location after registration to the reference coordinate system. Because registration is estimated from the data, the aligned coordinate need not coincide exactly with the spot’s underlying location in the reference frame. We denote this latent true location by 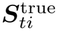. The relationship between the estimated aligned coordinate and the latent true coordinate, together with the associated alignment uncertainty, is introduced below in Section “Propagation of alignment uncertainty”. An unindexed ***s*** ∈ ℝ^2^ denotes a fixed location in the reference coordinate system at which the spatially varying coefficients are evaluated.

#### Model setup

For spot *i* in section *t*, MAISE-map introduces a shared latent representation 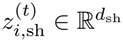 and a condition-specific representation 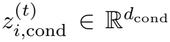, while the biological condition of the section, such as control or treated, is encoded separately by *d*^(*t*)^. The shared representation captures tissue structure that is preserved across sections and is therefore used to establish cross-section correspondence, whereas the condition-specific representation captures biological or experimental variation that should not influence the alignment.

The encoder of MAISE-map is implemented as a graph-based conditional variational autoencoder. For each section *t*, we construct a spatial nearest-neighbor graph *G*^(*t*)^ = (*V*^(*t*)^, *E*^(*t*)^). GraphSAGE layers jointly encode expression and spatial information [62], and parameterize Gaussian approximate posteriors for the shared latent variable 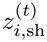 and the condition-specific latent variable 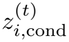. The decoder combines these latent components with the spatial coordinates and the condition encoding *d*^(*t*)^ to reconstruct the raw counts under a negative-binomial likelihood with gene-specific dispersion.

MAISE-map is trained using the composite objective

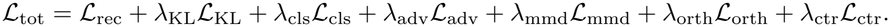

Here, *L*_rec_ is the negative-binomial reconstruction loss and *L*_KL_ regularizes both latent components toward independent standard Gaussian priors. The classification loss *L*_cls_ encourages 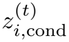 to retain condition-associated information, whereas the adversarial loss *L*_adv_, implemented using gradient reversal [63], discourages condition information from entering 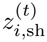. The maximum mean discrepancy penalty *L*_mmd_ further aligns the shared latent distributions across conditions [64], while *L*_orth_ reduces dependence between the shared and condition-specific latent dimensions. Finally, *L*_ctr_ regularizes the condition-specific representation toward zero for spots from the designated baseline biological condition, thereby defining the latent baseline.

#### Super-spot pooling and anchor construction

After fitting the latent model, MAISE-map pools neighboring spots into super-spots to stabilize correspondence estimation and reduce computational cost. For each section *t* ∈ {*t*_ref_, *t*_qry_}, spots are clustered by *K*-means using the scaled spatial coordinates. For super-spot *a*, we record the pooled coordinate 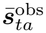, pooled shared latent representation 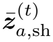, and pooled magnitude of the condition-specific representation 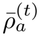. Super-spots with large condition-specific magnitudes are excluded from anchor construction to reduce the influence of condition-associated expression differences on alignment.

Candidate anchors are defined as mutual nearest neighbors between reference and query super-spots in the shared latent space. The resulting anchor set is

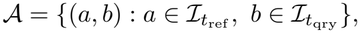

where *a* and *b* index reference and query super-spots, respectively. Anchor pairs are further filtered to remove spatial-distance and displacement outliers.

#### Rigid initialization

The retained anchors provide an initial rigid registration of the query section to the reference section. MAISE-map estimates a rotation matrix *R*_0_ ∈ ℝ^2×2^ and translation vector ***t***_0_ ∈ ℝ^2^ by solving

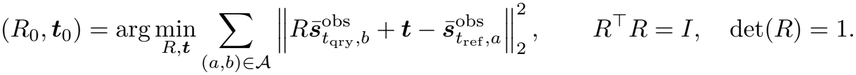

The rigidly transformed query coordinate is

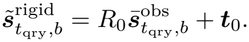

This transformation serves only as an initialization for the subsequent nonlinear registration.

#### Conformal support-based soft correspondence

Following rigid initialization, MAISE-map constructs soft query-to-reference correspondences using both spatial proximity and shared-latent similarity. For query super-spot *b*, let 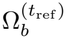 denote its candidate reference neighborhood. For 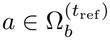, the correspondence cost is

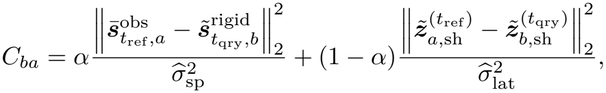

where 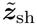 denotes the shared latent representation, *α* ∈ [0, 1] controls the relative contribution of spatial and latent information, and 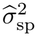 and 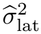 are global calibration scales. Candidate weights are defined by *ω*_*ba*_ ∝ exp(-*C*_*ba*_*/ η*) 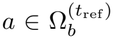, and the resulting soft target coordinate for query super-spot *b*, expressed in the reference frame, is

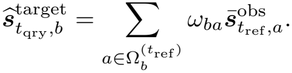

Reference support is summarized by the soft-min nonconformity score

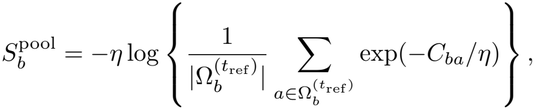

where large values indicate weak support for the query super-spot in the reference section.

Let 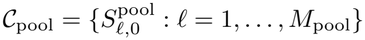 denote calibration scores from mapped or approximately mapped super-spots. The corresponding conformal support *p*-value is

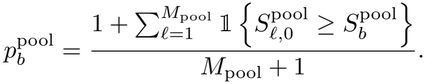

Small values indicate weak reference support. Benjamini–Hochberg correction [65] is then applied to obtain support *q*-values 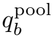.

#### Conformal-gated thin-plate-spline warping

The pooled conformal scores determine which soft correspondences contribute to the nonlinear warp. At gating threshold *q*_TPS_, we retain

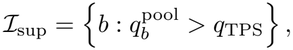

and exclude poorly supported super-spots from TPS fitting.

For each retained query super-spot, define the residual displacement

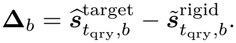

A robust displacement filter removes correspondences with displacement vectors far from the median pattern among supported locations. The remaining set, *I*_TPS_, is used to estimate the thin-plate-spline transformation [66],

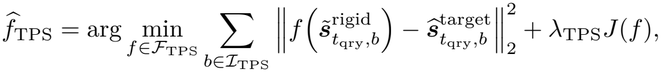

where *J* (*f*) is the TPS bending-energy penalty and *λ*_TPS_ controls smoothness. The aligned query coordinates are

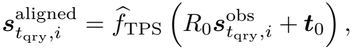

whereas the reference coordinates remain fixed,

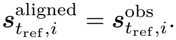

#### Spot-level detection of unmapped regions

After nonlinear registration, MAISE-map reassesses reference support at the original spot resolution. For query spot *i*, the spot-level candidate cost 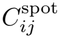 combines aligned spatial distance and normalized shared-latent distance over candidate reference spots 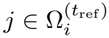. The corresponding nonconformity score 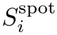 is defined using the same soft-min construction as above, with spot-level calibration scales and temperature.

Using spot-level calibration scores *C*_spot_, we obtain conformal support *p*-values 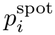 and BH-adjusted support *q*-values 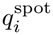. At target FDR level *q*_0_, spots are classified as unmapped according to

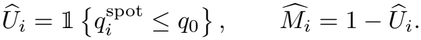

#### Alignment uncertainty quantification

MAISE-map quantifies alignment uncertainty by repeatedly perturbing the estimated correspondence structure and refitting the rigid and nonlinear transformations. For a fixed query section *t*_qry_ and tracked spot *i*, let 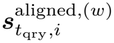 denote its aligned coordinate in refit *w*, where *w* = 1, …, *W*_*i*_ indexes the *W*_*i*_ refits for spot *i*. The spot-specific coordinate covariance across refits is estimated as

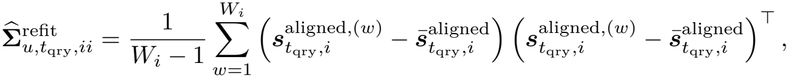

where

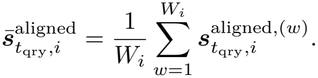

### Details for MAISE-infer

We consider data from *T* tissue sections profiled on a common spatial omics platform. For section *t*, let 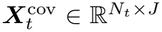 denote the covariate matrix, with row 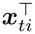, and let 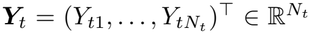 denote the continuous response vector for a single gene. Response preprocessing is described in “Implementation details for MAISE.”

#### Model setup

For spot *i* in section *t*, we assume that there exists a well-defined but unobserved true location in the common reference coordinate system. We denote this latent coordinate by 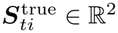, and write

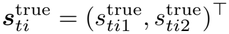

for its unobserved realized value. The collection

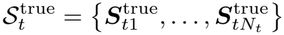

defines the latent true coordinate field for section *t*. Both 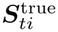 and the estimated aligned coordinate 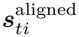 are expressed in the same reference coordinate system.

At the latent true location 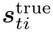, we consider the spatially varying-coefficient model

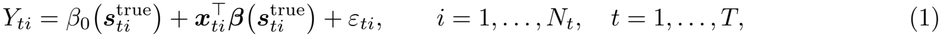

where ***β***(***s***) = {*β*_1_(***s***), …, *β*_*J*_ (***s***)}^⊤^ contains the spatially varying effects of the *J* covariates and *β*_0_(***s***) is a spatially varying intercept. We assume 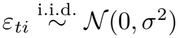. For convenience, set *x*_*ti*,0_ = 1, define

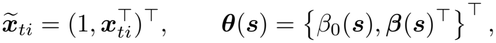

and let ***h*** = (*h*_0_, …, *h*_*J*_)^⊤^ denote the coefficient-specific smoothing bandwidths.

We estimate the coefficient functions locally using kernel-weighted estimating equations. If the latent true coordinates were observed, then at a target location ***s*** ∈ ℝ^2^, the *j*th component of the estimating function would be

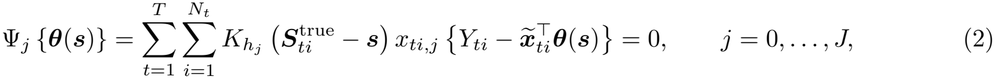

where 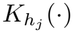 is a two-dimensional Gaussian kernel with bandwidth *h*_*j*_. Each coefficient is therefore estimated primarily from observations near ***s***, with its bandwidth determining the corresponding spatial smoothing scale. The bandwidths govern estimation only and do not alter the underlying coefficient functions.

#### Estimation method

To estimate the coefficient functions in (1), we use coefficient-specific smoothing scales ***h*** = (*h*_0_, *h*_1_, …, *h*_*J*_)^⊤^, including the intercept bandwidth. Specifically, estimation is carried out using a backfitting algorithm that alternates between updating each coefficient function conditional on the others and selecting its corresponding bandwidth by optimizing a univariate criterion, such as AICc or cross-validation, while holding the remaining bandwidths fixed [67].

More specifically, we begin by initializing all coefficient functions using a common bandwidth. We then proceed iteratively. At each iteration, we construct partial residuals by removing the fitted contributions of all covariates except the one currently being updated, and we update the corresponding coefficient surface by fitting a local constant kernel-weighted regression to these partial residuals, together with its associated bandwidth. This process is repeated over all coefficients, including the intercept term, until successive updates become negligible. The procedure is summarized below.

### Backfitting algorithm for the multiscale spatially varying-coefficient model

During backfitting, we evaluate the coefficient surfaces at the aligned spot coordinates 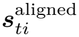. The kernel adjustment for uncertainty in the latent true locations is specified below. Let *x*_*ti*,0_ ≡ 1 denote the intercept term, and let *H*_*j*_ denote the candidate bandwidth set for coefficient *j, j* = 0, 1, …, *J*.

1. **Initialization**. Choose an initial common bandwidth *h*^(0)^ and fit model (1) to obtain initial coefficient Estimates 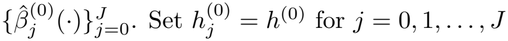.
2. **Iterative updating**. For iteration *m* = 1, …, *M*, repeat the following steps for each *j* = 0, 1, …, *J* :
  a. Compute the partial residuals,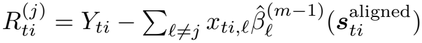.
  b. Select the bandwidth, 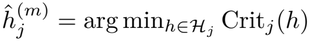, where Crit_*j*_(*h*) denotes a bandwidth selection criterion based on the corresponding local constant fit.
  c. Update the coefficient function 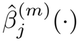 by locally regressing 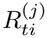 on *x*_*ti,j*_ using the selected bandwidth 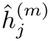.
3. **Convergence check**. Stop the algorithm if

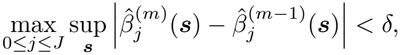

where *δ >* 0 is a prespecified tolerance.
4. **Output**. Return the final estimates, 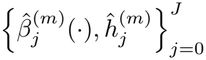.

#### Propagation of alignment uncertainty

To propagate uncertainty from MAISE-map into downstream inference, we regard the aligned coordinates as error-prone surrogates for the latent true coordinates and adopt a Berkson-type error model,

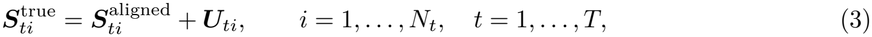

where ***U***_*ti*_ ∈ ℝ^2^ denotes uncertainty in the spatial location induced by the estimated cross-section transformation.

Because a common spatial transformation is estimated for all locations within a section, the resulting alignment errors are generally correlated across locations. We therefore model them jointly as

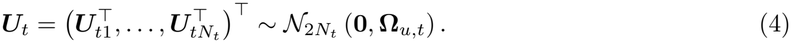

The 2 × 2 block

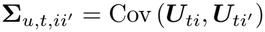

of **Ω**_*u,t*_ describes alignment uncertainty at individual locations when *i* = *i*′ and dependence induced by the shared estimated transformation when *i* ≠ *i*′. Thus 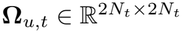 is the joint coordinate covariance and **Σ**_*u,t,ii*′_ ∈ ℝ^2×2^ is one of its blocks; hats denote estimates from the fitted alignment-uncertainty model. Coefficient covariances after uncertainty propagation are denoted by **V**, as defined below.

To incorporate alignment uncertainty into local estimation, use the augmented covariate vector 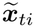, with *x*_*ti*,0_ = 1, and the full bandwidth vector ***h***. Conditional on a realization of the alignment errors, the *j*th component of the local estimating function at location ***s*** is

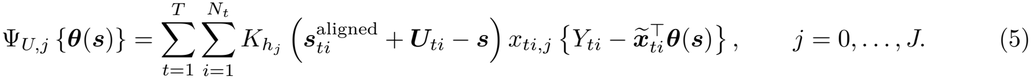

#### Point estimation under marginal alignment uncertainty

Because the true coordinates are unobserved, we replace (5) by its expectation over the alignment uncertainty conditional on the aligned coordinates. The resulting estimator 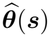 solves

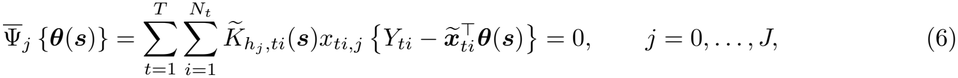

where

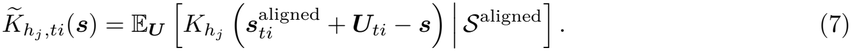

Thus, each kernel weight is averaged over the distribution of the possible true location of the corresponding observation.

Under (4), the marginal distribution of ***U***_*ti*_ depends only on the diagonal block **Σ**_*u,t,ii*_. For the Gaussian working kernel, (7) has the closed form

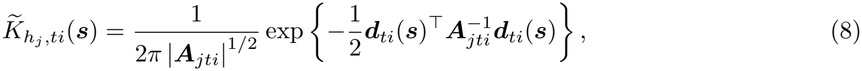

where

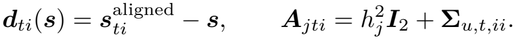

Marginal alignment uncertainty therefore broadens the local kernel according to the location-specific uncertainty **Σ**_*u,t,ii*_.

This adjustment uses only the marginal distribution of each location’s alignment error. Alignment-error fields with identical marginal uncertainties but different cross-location dependence therefore yield the same expected kernel. Such dependence can nevertheless contribute substantially to the sampling variability of the estimated spatial effects. The following subsection propagates this joint alignment uncertainty into the coefficient covariance.

#### Alignment-induced covariance

The expected-kernel estimator accounts for the marginal uncertainty of each aligned location but does not capture variation across plausible joint coordinate fields. This distinction is important because uncertainty in a shared spatial transformation generally induces correlated displacements across locations within a section. We therefore propagate the joint alignment uncertainty into the covariance of the estimated spatial effects.

Let 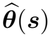 denote the expected-kernel estimator and, for a realization ***U*** of the alignment-error field, let 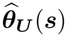 denote the estimator that would be obtained using the corresponding latent coordinates. Centering at the population smoothing target ***θ***_***h***_(***s***), with the bandwidth vector held fixed, gives the decomposition

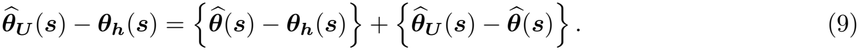

The first term represents ordinary response-sampling variation, whereas the second represents additional variation induced by uncertainty in the latent coordinate field.

Let

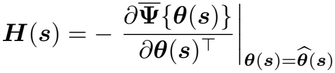

denote the sensitivity matrix of the expected estimating equation. A first-order expansion gives

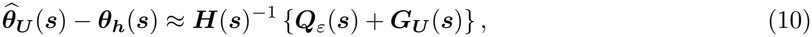

where ***Q***_*ε*_(***s***) is the perturbation of the estimating equation induced by response sampling and

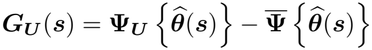

is the perturbation induced by a plausible realization of the latent coordinate field.

It follows that the total coefficient covariance is

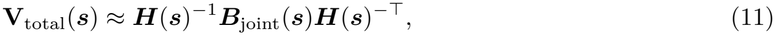

where

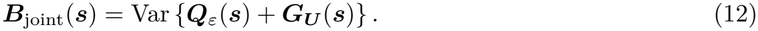

To distinguish the propagated coefficient covariance from coordinate covariance, define the response and alignment contributions as

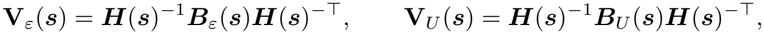

where ***B***_*ε*_ = Var(***Q***_*ε*_) and ***B***_*U*_ = Var(***G***_***U***_) are score covariances. Each **V** is a (*J* + 1) × (*J* + 1) matrix with rows and columns indexed by *j* = 0, …, *J*, including the intercept. For *a* ∈ {*ε, U*, total}, the scalar coefficient variance is *V*_*a,j*_(***s***) = [**V**_*a*_(***s***)]_*jj*_; the same convention applies to their estimates. Under conditional independence between alignment uncertainty and response noise, the cross-covariance vanishes and ***B***_joint_ = ***B***_*ε*_ + ***B***_*U*_. Consequently, under this condition, **V**_total_ ≈ **V**_*ε*_ + **V**_*U*_. Otherwise, the corresponding propagated cross-covariance terms must also be retained. The joint formulation in (12) does not require the additive decomposition.

For computational efficiency, we estimate ***B***_joint_(***s***) using a score-level joint bootstrap with *W* replicates. For replicate *w* = 1, …, *W*, let 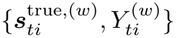 denote a bootstrap realization of the latent coordinate field and responses. Here 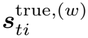 is a coordinate draw from the fitted alignment-uncertainty distribution.

We define

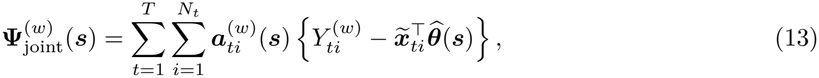

where the *j*th component of 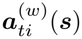 is 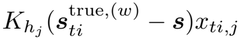. We estimate the joint score covariance by

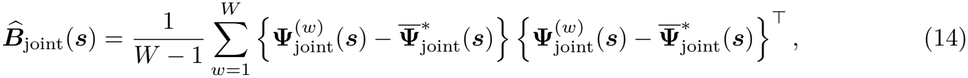

where 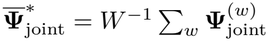. The total covariance estimator is then

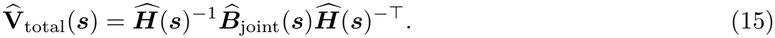

Because each bootstrap replicate perturbs the coordinates jointly, (14) preserves the cross-location dependence induced by uncertainty in the shared spatial transformation without requiring the full coordinate covariance matrix to be formed explicitly.

### Local inference via *t*-tests

For each coefficient *j* = 0, …, *J* and spatial location 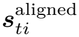, we test the local null hypothesis 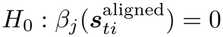 using a pointwise *t*-statistic,

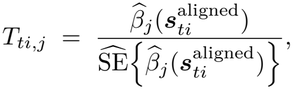

where 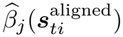 is the estimated coefficient surface evaluated at 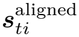 and the standard error is taken from the total coefficient covariance,

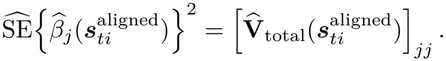

At 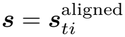, the pointwise 95% confidence interval is

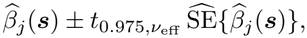

where *t*_0.975,*ν*eff_ is the 97.5th percentile of the *t* distribution with the effective degrees of freedom defined below. The total standard error includes both response-sampling and alignment uncertainty. For comparison, the naive interval uses the response-sampling standard error alone. Interpreting these intervals and tests as inference on the true coefficient *β*_*j*_ requires the bias *β*_*j*,***h***_ − *β*_*j*_ to be negligible at the reported scale; the total standard error quantifies variance about the smoothing target and does not itself correct smoothing bias [68, 69].

We use a Satterthwaite approximation to account for the differing precision of the two variance estimates. The analytical component has residual degrees of freedom *ν*_*ε*_ = *n* − tr(*S*), where *n* is the number of observations and *S* is the overall hat matrix. The alignment component, estimated from *W* replicates, has *ν*_*U*_ = *W* − 1 degrees of freedom. The test statistic is therefore approximated by

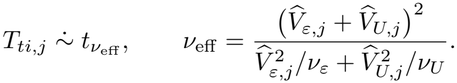

As alignment uncertainty becomes negligible, *ν*_eff_ → *ν*_*ε*_, recovering the conventional reference distribution; when alignment uncertainty dominates, *ν*_eff_ → *W* − 1.

### Gene-level testing and false discovery rate control

For each real-data analysis, we use the same fitted locations for all genes. These are the coordinates of 10,000 randomly sampled reference cells for MERFISH and all retained reference spots for Visium. For each gene *g* and covariate *j*, we compute two-sided pointwise *p*-values using total standard errors that account for alignment uncertainty. We combine the unadjusted *p*-values across fitted locations using the Cauchy combination test [25]. The resulting gene-level *p*-value, 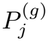, tests the global null hypothesis that 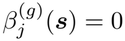 at all fitted locations.

For each covariate, we rank all tested genes by 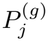 and apply the Benjamini–Hochberg procedure at the prespecified false discovery rate (FDR) *q* [65]. The rejected hypotheses define the set of discoveries *D*_*j*_. For Fig. 4f, we calculate the fraction of genes with local *P* ≤ 0.05 within each module at each fitted location. We subtract the corresponding fraction across all 1,939 gene-level significant genes used for clustering to obtain a relative-hotspot score. For each module, fitted locations at or above the 85^th^ percentile of these scores are selected as hotspot candidates, including ties.

### Simulations

We conduct comprehensive simulations to evaluate the performance of MAISE-map and MAISE-infer. To assess alignment accuracy, we consider four scenarios of increasing difficulty. We evaluate MAISE-infer under the same scenarios by generating responses at the true spatial coordinates according to

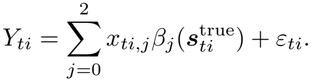

Here *x*_*ti*,0_ = 1, and *x*_*ti*,1_ is coded as −1*/*2 for the control (reference) section and +1*/*2 for the case (query) section. The continuous covariate *x*_*ti*,2_ and the errors *ε*_*ti*_ are drawn independently from *N*(0, 1). The three coefficient surfaces, fixed across replicates and scenarios, comprise signed vertical bands for the intercept, a positive central hotspot separated from a negative peripheral region by an exact-null annulus for the condition effect, and four spatially separated signed bumps for the continuous-covariate effect. We quantify local spatial variation using

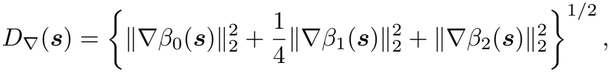

where ∇*β*_*j*_(***s***) denotes the spatial gradient of the true coefficient surface. The factor 1*/*4 is the squared condition code, 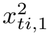, in both sections. Larger values of *D*_∇_(***s***) indicate greater local spatial variation.

To evaluate gene-level inference, we simulate 100 genes across *T* = 4 sections, with one control and one case section per batch across two batches. Responses are generated as

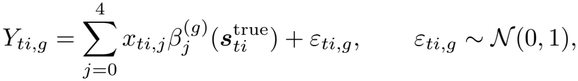

where *x*_*ti*,0_ = 1, *x*_*ti*,1_ and *x*_*ti*,2_ indicate condition and batch, respectively, and *x*_*ti*,3_ and *x*_*ti*,4_ represent two of three cell-type proportions drawn from section-specific Dirichlet distributions. Gene-specific coefficient surfaces are constructed from random linear combinations of nine spatially localized bumps and held fixed across replicates. Of the 100 genes, 80 are globally null 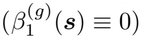, whereas 20 exhibit spatially varying condition effects. For each gene, we aggregate two-sided local condition-effect *P* values across all fitted locations in the reference section using the Cauchy combination test, followed by Benjamini–Hochberg correction across genes at an FDR level of *q* = 0.05.

### Real data analyses

#### Down syndrome mouse brain MERFISH dataset

As the original dataset lacks anatomical region annotations, we identify spatial domains using BANKSY [70] and annotate them based on marker gene expression and the Allen Mouse Brain Reference Atlas [71]. To evaluate the prioritization of triplicated genes, we rank all genes by their mean estimated disease-associated effect across fitted locations, treating triplicated genes as positives and the remaining genes as background negatives. We assess ranking performance using the area under the receiver operating characteristic curve (AUROC) and average precision (AP). AUROC measures the probability that a randomly selected triplicated gene ranks above a background gene, with ties assigned half credit. AP summarizes precision across ranking thresholds, weighted by successive increases in recall. To characterize spatial variation in disease-associated effects with distance from the subventricular zone (SVZ), we calculate the Euclidean distance from each fitted location to the nearest cell annotated as SVZ. We then group fitted locations into 100-*µ*m distance bins spanning 0–1,500 *µ*m and summarize the estimated disease-associated effects within each bin using the median and interquartile range (IQR). For spatial gene-module identification, we preprocess the gene-by-location matrix of estimated disease-associated effects by winsorizing extreme values and scaling each gene’s effect profile by its median absolute magnitude. We then perform principal component analysis (PCA) for dimensionality reduction and identify gene modules using Leiden clustering [72]. To characterize the biological functions of the identified modules, we perform gene-set over-representation analysis using cell-type marker sets from the Allen Brain Cell Atlas [73], Gene Ontology (GO) annotations [74], and mouse MSigDB Hallmark gene sets [75]. Enrichment is assessed using one-sided hypergeometric tests, with all 495 measured genes as the background and a minimum of five measured genes required per gene set. We adjust the resulting *P* values for multiple testing using the Benjamini–Hochberg procedure.

For the neuron-restricted analysis, we annotate neuronal cell types using MapMyCells [73]. Library size and cell volume are natural-log-transformed and z-standardized within each sample. Disease effects are reported on the scale defined in Section “Implementation details for MAISE”. Bandwidths are selected using AICc-guided backfitting.

#### Visium mouse dataset of Alzheimer’s disease

For MAISE-infer analysis, we first restrict the Visium data to the common spatial support and retain genes shared by both sections with at least three raw UMI counts in at least 1% of the pooled spots, yielding 4,487 genes.

We perform cell-type deconvolution of the Visium data using cell2location [48], with reference expression profiles derived from the Allen Brain Cell Atlas whole-mouse-brain 10x Genomics v3 single-cell RNA-sequencing dataset (WMB-10Xv3) [73]. To evaluate established disease-associated signatures, we obtain curated gene sets for disease-associated microglia (DAM) [52] and disease-associated astrocytes (DAA) [53]. Intersecting these signatures with genes retained after quality control and analyzed by MAISE-infer yields 101 DAM genes and 147 DAA genes. Spatial gene modules and their associated functional enrichment are identified using the same clustering and over-representation analysis procedures as described for the MERFISH dataset.

For gene set enrichment analysis (GSEA), we include all 4,487 genes retained after quality control and analyzed by MAISE-infer. Genes are ranked according to gene-level *P* values obtained from the Cauchy combination test, and the resulting ranks are transformed into scores for preranked GSEA using the fgsea package [76].

### Implementation details for MAISE

For MAISE-map, encoder inputs are obtained by library-size normalization, log transformation, joint selection of highly variable genes across sections, and gene-wise standardization.

For MAISE-infer, count-based expression values for gene *g* are transformed as

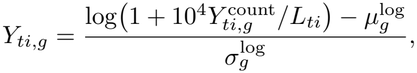

where *L*_*ti*_ is the library size of observation *i* in section *t*. The quantities 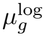 and 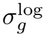 are the mean and standard deviation of the log-normalized expression of gene *g*, computed across all retained observations pooled across sections. Thus, MAISE-infer uses library-size-normalized, log-transformed expression standardized across the pooled analysis sample.

## Data availability

All datasets used in the two mouse brain applications are publicly available. The MERFISH data from six-month-old wild-type and Ts65Dn mice [26] are available from the NCBI Gene Expression Omnibus (GEO) under accession GSE280177. We analyze sections WT1 (GSM8591191) and DS2 (GSM8591195). The Visium data from 12-month-old wild-type and 5xFAD mice [46] are available under GEO accession GSE233208. We analyze sections WT321 (GSM7412926) and 5xFAD612 (GSM7412925). The whole-mouse-brain single-cell RNA sequencing reference used for cell-type deconvolution [73] is available from the Allen Brain Cell Atlas (WMB-10Xv3).

## Code availability

The MAISE software package and source code are available on GitHub at https://github.com/StaGill/MAISE.

## Acknowledgements

This work is supported by a Natural Sciences and Engineering Research Council of Canada (NSERC) Discovery Grant (RGPIN-2023-03854) and a Junior 1 Research Scholar award from the Fonds de recherche du Québec – Santé (FRQS; 358122), both to Qihuang Zhang. Celia M.T. Greenwood is supported by NSERC.

Qicheng Zhao is supported by a CANSSI Quebec Recruitment Scholarship (CQRS) from the Canadian Statistical Sciences Institute and a Doctoral Scholar Award from the DNA to RNA (D2R) Initiative at McGill University. The D2R Initiative is supported by the Canada First Research Excellence Fund (CFREF).

This research is enabled in part by support provided by Calcul Québec (https://calculquebec.ca) and the Digital Research Alliance of Canada (https://alliancecan.ca).

